# Spatial-frequency transitions across saccades shape visual processing during natural viewing

**DOI:** 10.64898/2026.12.24.776612

**Authors:** Maddalena Vasto, Fatima Calace, Giovanni Mario Capolongo, Alessio Fracasso, Antimo Buonocore

**Affiliations:** Department of Educational, Psychological and Communication Sciences, Suor Orsola Benincasa University of Naples, Naples, Italy; Department of Psychology, University of Padua, Padua, Italy, 35131

**Keywords:** transsaccadic integration, spatial frequency, natural scene viewing, fixation duration, gaze-contingent display change, eye movements

## Abstract

Peripheral vision guides eye movements during visual exploration. How does a peripheral preview influence subsequent foveal processing of the same region? In two gaze-contingent experiments, observers freely explored naturalistic scenes while we manipulated the spatial-frequency content of the peripheral preview. We predicted a preview benefit, with shorter first postsaccadic fixations on the same image after congruent than after incongruent previews. For incongruent previews, we further asked whether gaining or losing fine spatial detail across the saccade had different consequences for foveal processing. Relative to congruent viewing, losing fine spatial detail prolonged the first postsaccadic fixation by approximately 80 ms in Experiment 1 and 75 ms in Experiment 2. Gaining fine detail produced smaller costs. When observers gained fine detail, the first postsaccadic fixation was shorter than the preceding fixation in both experiments. When they lost detail, fixation duration increased across the saccade in Experiment 1 and remained relatively stable in Experiment 2. Together, these findings are consistent with a coarse-to-fine account of transsaccadic processing, whereby observers expect foveation to preserve the detail already visible in the periphery and reveal finer spatial information. The disappearance of previewed detail may violate this expectation and interfere with subsequent foveal processing.

## 1. Introduction

As we explore a scene, peripheral vision helps us decide where to look next, and each saccade brings the selected region into foveal view, allowing us to resolve finer spatial detail (Ludwig et al., 2014; Strasburger et al., 2011; Trouilloud et al., 2020). Despite these changes in retinal input, we perceive the world as stable and coherent (Melcher, 2011; Melcher & Colby, 2008; Stewart et al., 2020). How, then, does a peripheral preview shape subsequent foveal processing of that same region?

During free viewing, gaze is drawn to people and objects that help us interpret the scene (Murlidaran & Eckstein, 2026). Once our eyes land, the duration of the first fixation provides an indirect measure of ongoing visual processing (Henderson et al., 2013; Henderson & Smith, 2009). The interaction between central and peripheral vision is evident in gaze-contingent filtering studies, where fixations lengthened most when low spatial frequencies were attenuated in central vision or high spatial frequencies in the periphery. Central filtering also increased saccade amplitude, whereas peripheral filtering reduced it (Laubrock et al., 2013; Cajar et al., 2016). The influence of peripheral information on fixation duration extends to the specific region observers are about to inspect. Einhäuser et al. (2020), for example, found that the current fixation was shorter when the next saccade target contained luminance contrast than when it was isoluminant. To examine how this peripheral information contributes to subsequent foveal processing, researchers vary what observers see at the target location before the saccade while keeping the postsaccadic stimulus constant (for a review of the extrafoveal preview paradigm, see Huber-Huber et al., 2021). Readers, for example, typically fixate a word for less time after seeing it in the parafovea than after previewing a different letter string (Rayner, 1975; Dimigen et al., 2012). Both low and high spatial frequencies can support this benefit. Huang et al. (2026) found that valid previews of Chinese characters shortened first fixations regardless of whether the preview contained predominantly low or high spatial frequencies. In a two-saccade task, observers likewise spent less time fixating on the first target after previewing the full image than after seeing only its outline (Wolf et al., 2022). This preview benefit extends to objects in scenes (Castelhano & Pereira, 2018), faces (Huber-Huber et al., 2019; Buonocore et al., 2020), and oriented gratings (Liu et al., 2024), and may reflect both facilitation from valid previews and interference from invalid ones (Huber-Huber et al., 2021). The benefit can also depend on the timing of foveal input. Melcher and Deodato (2026) found that observers judged a face’s tilt more quickly when its orientation (upright or inverted) matched the preview, but a blank interval of just 50 ms between preview and target abolished this advantage.

Presaccadic information can remain available well into the next fixation. In humans, activity in foveal V1 carried information about the shape of peripheral targets even when they disappeared before foveation (Kämmer et al., 2026). Using magnetoencephalography, Fabius et al. (2020) showed that presaccadic spatial frequency information remained decodable for about 200 ms after the saccade. In macaques, foveal neurons in the superior colliculus exhibited enhanced visual reafferent responses to the same postsaccadic stimulus when its spatial frequency differed from the preview (Zhang et al., 2025). This sensitivity to transsaccadic visual changes within an oculomotor structure raises the possibility that the correspondence between peripheral and foveal information may influence the timing of subsequent eye movements.

Importantly, a peripheral preview may facilitate subsequent foveal processing even in the absence of physical identity (Buonocore et al., 2020). Because foveation normally allows us to resolve finer spatial detail, gaining detail across a saccade may have different consequences for processing speed than losing it. Blurring a scene during a saccade, for example, can prolong the ensuing fixation (Glaholt et al., 2013; Henderson et al., 2014). However, this manipulation both reduces the detail available at fixation and introduces a mismatch with the preview.

In two gaze-contingent experiments, observers freely explored naturalistic scenes while we manipulated the spatial-frequency content of the peripheral preview. Within each comparison, we held the presaccadic foveal image and the postsaccadic scene constant. We predicted a preview benefit, with shorter first postsaccadic fixations following congruent previews. For incongruent previews, we further asked whether gaining or losing fine spatial detail across the saccade had different consequences for subsequent foveal processing. Finally, we examined how differences between preview conditions evolved across successive fixations.

## 2. Methods

### 2.1 Participants

The datasets comprised 28 participants in Experiment 1, of whom 24 provided demographic information (20 women, mean age = 23.88 years, SD = 3.76, range = 19–35 years). Experiment 2 included 23 participants (18 women, mean age = 21.96 years, SD = 2.92, range = 18–28 years). After trial selection and participant screening (Sections 2.5 and 2.7), the primary samples included 20 and 21 participants, respectively. Neither experiment was preregistered. Participants were students enrolled in psychology courses in the Department of Educational, Psychological and Communication Sciences at Suor Orsola Benincasa University of Naples. Participation was voluntary, and participants received neither financial compensation nor course credit. All were naive to the study’s purpose, reported normal or corrected-to-normal vision, and provided written informed consent in accordance with the Declaration of Helsinki. The local ethics committee of Suor Orsola Benincasa University approved the study. Before data collection, we set a target of approximately 20 participants per experiment after applying the inclusion criteria. This target was based on previous research on transsaccadic preview effects (e.g., Buonocore et al., 2020).

### 2.2 Apparatus, eye tracking, and display timing

Sessions took place in a dark room illuminated only by the experimental display and an operator monitor positioned behind the participant and facing away. Participants viewed the display at 62 cm, with their heads stabilized by a chin and forehead rest. Binocular eye movements were recorded at 500 Hz with a LiveTrack Lightning eye tracker (Cambridge Research Systems, Rochester, UK), which estimated gaze direction from the pupil and Purkinje image centers. A nine-point binocular calibration was performed on a 3 × 3 grid using LiveTrack Viewer. Calibration was accepted only when the estimated error was below 0.5° for each eye.

We programmed the experiments in MATLAB R2023a (MathWorks, Natick, MA, USA) using Psychophysics Toolbox 3 (Brainard, 1997; Pelli, 1997). A dedicated graphics processor drove a 27-inch LCD monitor at 1920 by 1080 pixels and 144 Hz (nominal frame duration, 6.94 ms). A DATAPixx3 system (VPixx Technologies, Saint-Bruno, Canada) controlled display timing. Stimulus presentation was synchronized to the vertical refresh. The viewing geometry yielded 37.34 pixels/degree.

### 2.3 Stimuli and experimental design

The stimuli were naturalistic color scenes generated with DALL·E via ChatGPT. Each scene depicted a natural environment with a single animal as the principal object. Experiment 1 used 21 scenes. Experiment 2 used the same 21 scenes plus 10 additional scenes. Each image was presented centrally at its native resolution of 1024 by 1024 pixels (approximately 27.4° by 27.4°). All versions of a scene were derived from the same source image, preserving scene identity, object locations, and geometry while varying spatial frequency content.

#### 2.3.1 Spatial-frequency filtering

Spatial-frequency filtering was applied independently for each RGB channel using custom MATLAB functions operating in the Fourier domain. After centering the two-dimensional Fourier spectrum, a radially symmetric Gaussian low-pass mask was defined as

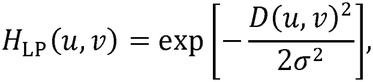

where

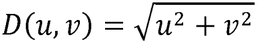

is the radial distance from the zero-frequency component in discrete Fourier-bin coordinates. The complementary high-pass mask was

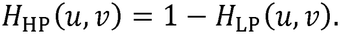

We multiplied the centered spectrum by the selected mask, reconstructed each channel by inverse Fourier transform, and rescaled the resulting RGB image globally to [0, 1]. The parameter *σ* denotes the standard deviation of the Gaussian mask in Fourier bins. One bin corresponded to approximately 0.0365 cycles/degree. Thus, *σ*=5 and *σ*=10 corresponded to Gaussian frequency scales of approximately 0.182 and 0.365 cycles/degree. We defined the half-amplitude cutoff in Fourier bins as

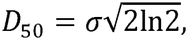

which yielded approximately 0.215 cycles/degree for *σ* =5 and 0.429 cycles/degree for *σ*=10. In Experiment 1, H denotes the unfiltered source image and L its low-pass version (*σ*=5). In Experiment 2, H and L denote the high-pass and low-pass versions generated with complementary filters (*σ*=10).

#### 2.3.2 Gaze-contingent image composition

Before the critical saccade (Section 2.4.1), a gaze-contingent, radially symmetric Gaussian transparency mask blended the foveal and peripheral components of the scene (Figure 1C). The mask extended 130 pixels (3.48°) on either side of the current gaze position along each axis. The resulting blending region measured 261 by 261 pixels (approximately 6.99° × 6.99°). The transparency value controlling the peripheral contribution was

**Figure 1.**
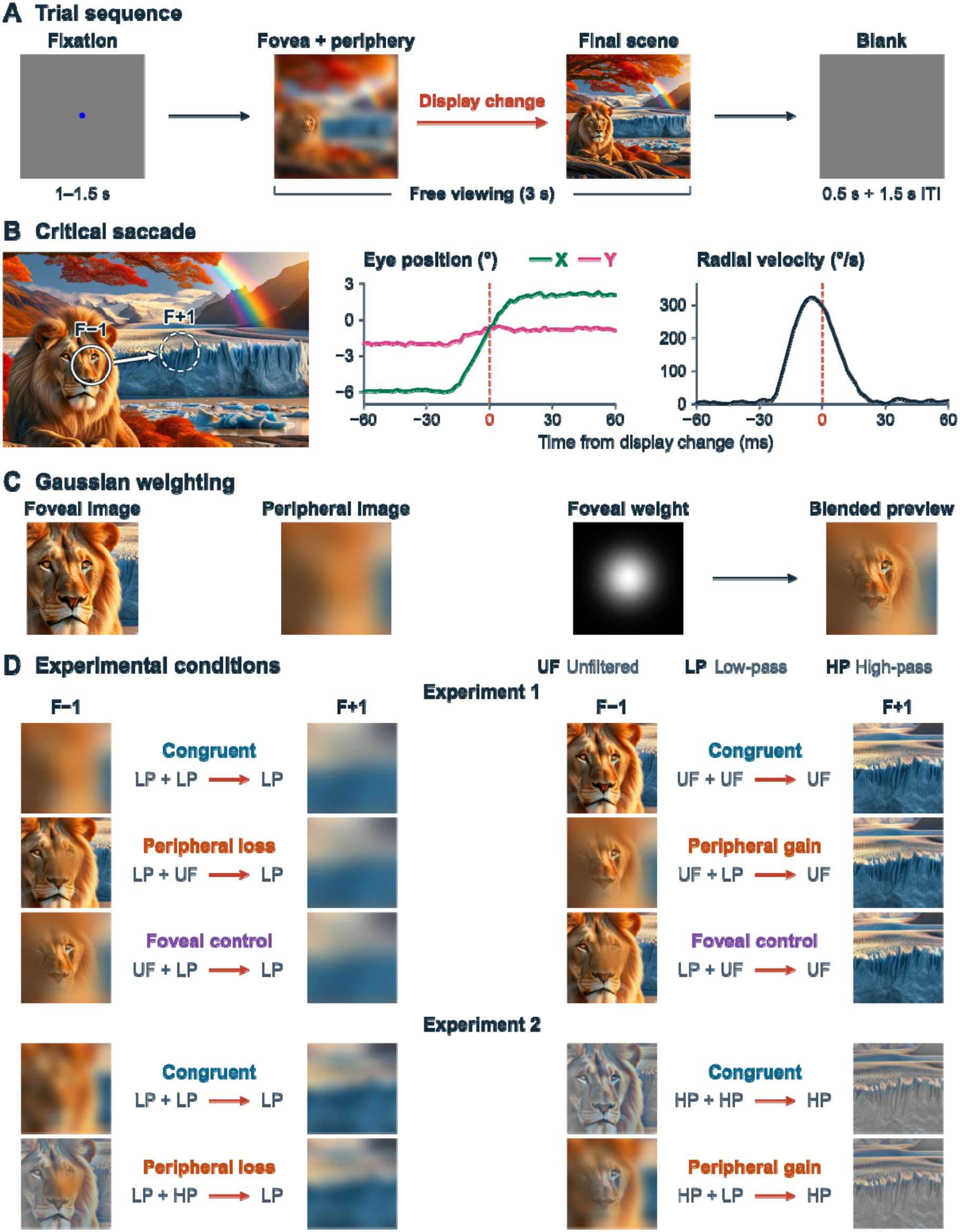
Experimental design and gaze-contingent manipulation of spatial frequency content. **(A)** Trial sequence illustrated for a peripheral gain trial in Experiment 1. Each trial began with a central fixation dot presented for 1–1.5 s, followed by 3 s of free scene viewing. Initially, the unfiltered foveal region was surrounded by a low-pass-filtered periphery. The first saccade satisfying the predefined velocity and timing criteria triggered a display update (red arrow), rendering the entire scene unfiltered for the remainder of the viewing interval. A 0.5-s blank was followed by a 1.5-s intertrial interval (ITI). **(B)** Eye movement recordings from an individual trial corresponding to the condition illustrated in A. Solid and dashed circles indicate gaze positions during the fixations immediately preceding (f−1) and following (f+1) the critical saccade, respectively. Horizontal (x) and vertical (y) eye position and radial velocity are aligned to the estimated time of the display change (vertical dashed red lines, 0 ms). **(C)** Construction of the gaze-contingent presaccadic image. A radially symmetric Gaussian window centered on the current gaze position determined the relative contributions of the foveal and peripheral images. The foveal contribution was maximal at fixation and decreased smoothly with eccentricity as the peripheral contribution increased. **(D)** Experimental conditions in Experiments 1 and 2. Each pair illustrates the simultaneously presented foveal and peripheral inputs at f−1, listed in that order, and the foveal input at the landing location at f+1. In congruent trials, both presaccadic inputs matched the postsaccadic image. Peripheral gain and loss changed the spatial frequency content at the upcoming fixation location. The foveal control, included only in Experiment 1, introduced a change at the presaccadic fixation location while preserving a congruent peripheral preview of the landing region. Stimulus examples were reconstructed using the fixation coordinates recorded in the trial shown in B.

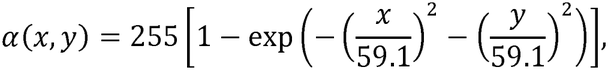

where *x* and *y* denote horizontal and vertical offsets from gaze in pixels. The scale parameter on each axis was 130/2.2 ≈ 59.1 pixels (1.58°). At the gaze center, *α*=0 and only the foveal image was visible. The relative weight of the peripheral image (*α* /255) increased smoothly with eccentricity. Outside the blending region, only the peripheral image was visible.

#### 2.3.3 Preview conditions

In Experiment 1, we manipulated the spatial-frequency content of the peripheral preview while holding the presaccadic foveal image and the postsaccadic scene constant within each comparison between congruent and peripheral-change trials. This design allowed us to assess how information available in peripheral vision influenced subsequent foveal processing of the same region. The design crossed postsaccadic image type (unfiltered or low-pass) with change locus (congruent, peripheral, or foveal), yielding six conditions (Figure 1D). On *congruent* trials, both the presaccadic foveal image and the peripheral preview matched the postsaccadic image. On *peripheral-change* trials, the preview of the landing region was incongruent with the image seen there after the saccade. On *foveal-change* trials, the presaccadic foveal region changed to match the surround during the saccade. This *foveal control* introduced a change at the presaccadic fixation location while preserving a congruent peripheral preview.

Experiment 2 omitted the foveal control and crossed postsaccadic image type (high-pass or low-pass) with peripheral preview congruency (congruent or incongruent), yielding four conditions (Figure 1D). In both experiments, *gain* denotes a transition from L to H and *loss* a transition from H to L at the location of the change. These labels describe the direction of the transition without implying a change in total image energy.

Each participant completed 150 trials in Experiment 1 or 140 trials in Experiment 2. Conditions occurred equally often within participants. Table 1 summarizes the design and block structure.

**Table 1.** Experimental design. Gaussian filter widths are expressed in Fourier bins.

| **Feature** | **Experiment 1** | **Experiment 2** |
|---|---|---|
| Scenes | 21 | 31 |
| H state | Unfiltered | High-pass, *σ* = 10 |
| L state | Low-pass, *σ* = 5 | Low-pass, *σ* = 10 |
| Conditions for each postsaccadic image | Congruent, peripheral change, foveal control | Congruent, peripheral change |
| Trials per participant | 150 | 140 |
| Trials per condition | 25 | 35 |
| Block structure | 5 × 30 trials | 4 × 30 trials + 1 × 20 trials |

### 2.4 Procedure

Participants were instructed to explore each scene freely without searching for a specified target or making an explicit response. Each trial began with a blue central fixation dot (radius 0.10°, approximately 4 pixels) on a mid-gray background (RGB = 126, 126, 126). The fixation interval was drawn uniformly from 1 to 1.5 s. The scene appeared at the end of this interval regardless of gaze position and remained visible for 3 s (Figure 1A).

To encourage attention to scene content, participants were informed that they would be asked four questions at the end of the session about the perceived relative frequency of different features across the images. Each question presented two alternatives. Responses were available from 47 of the 51 participants across the two experiments. Of these respondents, 61.7% reported seeing more summer than winter landscapes, 66.0% more animals on the left than on the right, 66.0% more multicolored than single-colored animals, and 74.5% more large than small animals. No trial-by-trial response or explicit judgment about the display changes was required.

#### 2.4.1 Online detection of the critical saccade

On each display iteration, the program requested the seven most recent eye-tracker samples. Horizontal and vertical sample-to-sample displacements were converted to degrees and multiplied by the sampling rate to obtain radial speed in degrees per second,

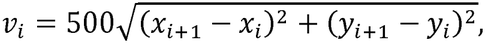

where *x*_*i*_ and *y*_*i*_ denote gaze coordinates in degrees. Seven samples yielded six speed estimates over a 12-ms interval. A trigger required at least one estimate above 200°/s and all six estimates below 500°/s. The upper limit prevented a large, abrupt displacement from triggering the display update.

A probabilistic timing criterion also constrained the trigger. On each display iteration, the program compared the current frame number with a random integer drawn anew from [115,172]. The frame number had to exceed this value. At 144 Hz, the limits corresponded to approximately 0.80 and 1.19 s after scene onset. The timing criterion could first be met at frame 116, became progressively easier to satisfy through frame 172, and was always met thereafter.

The first saccade satisfying both criteria triggered the display update on the next refresh. The postsaccadic image remained visible until the end of the scene interval. Its presentation duration was

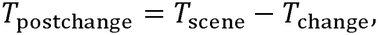

where *T*_scene_ = 3 s and *T*_change_ is the elapsed time from scene onset to the update. Only one update was permitted per trial. No blank or mask intervened between the presaccadic and postsaccadic images. Immediately after the display flip, the program stored the latest LiveTrack timestamp as the estimate of update time (Figure 1B). At scene offset, the display returned to mid-gray for 0.5 s, followed by a 1.5-s intertrial interval. The next trial began automatically. Participants could take a self-paced break after each block of 30 trials.

### 2.5 Eye-movement preprocessing and manual review

The online detector controlled the gaze-contingent display update. For offline analysis, we used the left eye, which was selected during preprocessing for each participant. Eye movements were identified from the recorded 500-Hz gaze data using a custom implementation of the adaptive event-classification algorithm described by Nyström and Holmqvist (2010). The algorithm was applied separately to each trial, treating invalid, missing, and padded samples as missing values. It generated initial classifications of saccades and postsaccadic glissades along with horizontal and vertical velocity, radial velocity, and radial acceleration traces.

The adaptive classifier was initialized with a peak velocity threshold of 100°/s, a noise multiplier of 5 standard deviations, and a 50-ms local noise window. The algorithm iteratively adjusted the initial threshold to estimate a global peak threshold based on noise. Once a candidate peak was identified, lower, locally adapted velocity thresholds determined saccade onset and offset. Candidate saccades had to contain at least four consecutive samples above the peak threshold and last at least 15 ms. Events separated by less than 30 ms could be merged. Template-based refinement of onset and offset was disabled.

Blinks and other invalid intervals were classified separately using the pupil trace, missing samples, and physiologically implausible velocity or acceleration values. We reviewed each trial in a custom graphical interface displaying horizontal and vertical eye positions, radial velocity, pupil size, experimental event markers, and automatically classified intervals. The reviewer could add or remove saccades, mark blinks or bad data, restore valid intervals, or exclude a trial. Saccade and invalid-data labels were mutually exclusive. Assigning a saccade cleared overlapping quality flags, and marking blinks or bad data removed overlapping saccade samples. All subsequent measurements used the manually reviewed intervals.

For each accepted saccade, amplitude was calculated in degrees as the Euclidean distance between gaze positions at onset and offset,

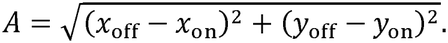

Peak velocity was defined as the maximum radial velocity within the reviewed interval,

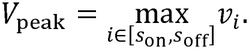

Saccade duration was calculated from the inclusive onset and offset sample indices,

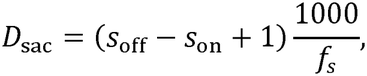

where *s*_on_ and *s*_off_ are the onset and offset sample indices and *f*_s_ = 500 Hz. Durations are expressed in milliseconds. If a saccade ended at the end of the available trace, we used the last valid sample for its endpoint. Fixations were derived from consecutive manually reviewed saccades. For saccades *k* and *k*+1 within the same trial, the intervening fixation was defined as

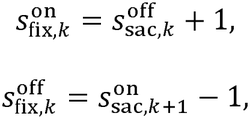

with duration

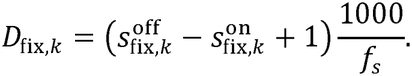

We retained an interval as a fixation only if its offset did not precede its onset. A fixation was valid only if every sample had a data-quality value of zero. Fixations were not inferred before the first reviewed saccade or after the last reviewed saccade in a trial.

The *critical saccade* was identified by locating the display update trigger between reviewed onset and offset, inclusive. We labeled the preceding fixation *f*−1 and the next three *f*+1, *f*+2, and *f*+3. Trials required usable eye data, a finite critical-saccade amplitude A≥ 2 ^°^, and valid *f*−1 and *f*+1 fixations.

After reviewing the initial results and gaze traces, we added two criteria. First, both *f*−1 and *f*+1 had to fall entirely within the recorded scene interval, from the first scene sample up to, but excluding, the first blank sample. Fixations extending beyond either boundary were excluded in full. Second, the critical saccade had to have a finite peak velocity satisfying *V*_peak_ ≤ 800^°^/s. This offline criterion applied to the entire saccade, whereas the online trigger used only the most recent seven samples. The same sample-quality and timing criteria were applied independently to *f*+2 and *f*+3. Each valid fixation retained its original index and contributed to the temporal analysis even when the other was missing. The preprocessing tables preserved all trials and identifiable fixation intervals, with separate flags for validity and analysis inclusion.

### 2.6 Statistical analysis

Linear mixed-effects models were fitted separately for each experiment by maximum likelihood in MATLAB. All models included random intercepts for participant and image, with an additional intercept for trial within participant in the temporal model. In Wilkinson notation, the sign ‘*’ includes all main effects and interactions. Subscript c denotes mean centering.

The primary and temporal models used treatment coding with H and congruent as reference levels and *f*−1 as the reference fixation. For the linear mixed-effects models, we used Satterthwaite degrees of freedom for fixed-effect tests and two-sided contrasts and reported pointwise 95% confidence intervals. Participants had to contribute at least five valid trials per condition. Both models were refitted with a stricter threshold of eight trials per condition, retaining 15 participants in each experiment. To assess the two additional exclusions, we also fitted the models with the timing criterion alone, the peak velocity criterion alone, and neither criterion. Participants’ eligibility and covariate means were recalculated for each sample.

#### 2.6.1 Primary and temporal fixation models

The primary model estimated the duration of the first postsaccadic fixation (*D*_+1_, in ms) as a function of postsaccadic image type (*S*), condition (*C*), and critical-saccade amplitude (*A*_*c*_), adjusting for presaccadic fixation duration (*D*_-1,c_). The primary model was

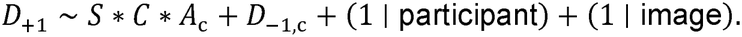

The factor *C* represented change locus in Experiment 1 (congruent, peripheral change, foveal control) and preview congruency in Experiment 2 (congruent, incongruent). We centered amplitude and *f*−1 duration across trials in each model and evaluated planned contrasts at their means.

To assess the preview benefit, we compared the duration of the first postsaccadic fixation following congruent and incongruent peripheral previews of the same postsaccadic image. For each transition direction, the preview cost was defined as the estimated fixation duration following an incongruent preview minus that following a congruent preview. Positive values therefore indicate shorter fixations following congruent previews. We quantified the difference between transition directions by subtracting the cost of gain from the cost of loss. In Experiment 1, we computed the corresponding contrasts for changes at the presaccadic fixation location and defined Ω as the difference between the peripheral and foveal loss-minus-gain contrasts. The planned primary contrasts were not adjusted for multiple comparisons.

In additional exploratory analyses, the mean peripheral preview cost was quantified by averaging the costs of loss and gain with equal weighting,

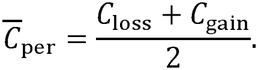

In Experiment 1, we also computed the corresponding mean cost of foveal changes and directly compared the two estimates,

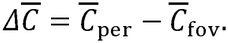

All contrasts were estimated using the fixed-effect coefficients and their full variance–covariance matrix.

The temporal model estimated fixation duration (*D*_*i*_) at each fixation index ( *F*_*i*_, *i* ∈ {-1,+1,+2,+3}). It included the full interaction of fixation index with postsaccadic image type and condition and a separate interaction between fixation index and critical-saccade amplitude,

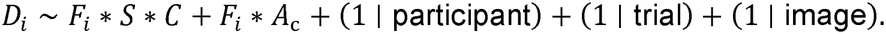

Fixation index was treated as a categorical factor, and saccade amplitude was centered across all included fixation observations. Contrasts between change and congruent trials were estimated at each fixation index at the mean saccade amplitude. To quantify how the preview effect evolved across the saccade, we subtracted the contrast at *f*−1 from that at *f*+1 and compared these changes between loss and gain. The same comparison was applied to the foveal controls in Experiment 1. Changes in the mean peripheral preview cost across the critical saccade were quantified as

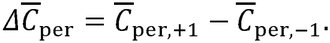

At *f−1*, these contrasts quantify differences between presaccadic visual configurations, as the display update had not yet occurred.

In both experiments, we applied Holm corrections separately to two families of tests. The first comprised comparisons between each change condition and its corresponding congruent control at f−1 (four tests in Experiment 1 and two in Experiment 2). The second comprised changes in fixation duration from f−1 to f+1 within each condition (six tests in Experiment 1 and four in Experiment 2). In Experiment 2, we additionally applied separate Holm corrections for each postsaccadic image type to a family of three tests comprising the two within-condition changes and their difference. The corresponding differences between change and congruent conditions in Experiment 1 were reported without multiplicity adjustment, as were the contrasts comparing temporal changes between loss and gain in both experiments.

For the additional exploratory factorial analyses, we applied Holm corrections separately within each experiment and participant-retention threshold. Tests were grouped into three families covering primary fixation contrasts, fixation-specific temporal contrasts, and changes across the critical saccade. Algebraically equivalent contrasts were counted only once within each family.

In an exploratory analysis, we expressed the change in fixation duration across the critical saccade as a percentage of the preceding fixation duration within each condition. Using the fixation durations estimated by the temporal model, we calculated

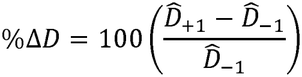

Positive and negative values indicate an increase and a decrease in fixation duration across the saccade, respectively.

#### 2.6.2 Presaccadic image configuration

For this and the local image analyses, we used the original Experiment 1 sample (1,939 trials from 20 participants) before the timing and peak velocity exclusions. Presaccadic fixation duration (*D*_−1_) was modeled as a function of foveal image state (*S*_fov_), peripheral preview state (*S*_per_), their interaction, and critical-saccade amplitude,

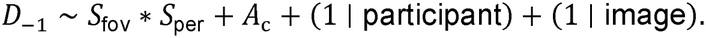

Both image states were coded as H (unfiltered) or L (low-pass). In the four presaccadic configurations (HH, HL, LH, LL), the first letter denotes the foveal image and the second the peripheral preview. We estimated the effect of peripheral filtering separately for each foveal state at mean saccade amplitude.

#### 2.6.3 Local image properties

We quantified local spatial frequency content within a circular patch with a 2° radius centered on the landing location. Using 64 radial frequency bins, we estimated the spectral centroid of the source, preview, and postsaccadic patches in cycles/degree. The signed change in the centroid was ΔSF = SF_post_ − SF_preview_.

Two models of *f*+1 duration were fitted separately for gain and loss. For the first model, the unfiltered and low-pass images were converted to grayscale, and the root-mean-square (RMS) difference between corresponding pixels was calculated within the two patches at the landing location. The model tested whether f+1 duration on peripheral-change trials varied with this local RMS difference (RMS_c_),

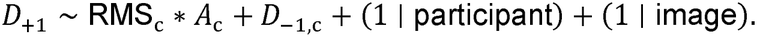

The second model also included the corresponding congruent trials and tested whether the standardized spatial-frequency centroid of the source patch (SF_z_) modulated the preview cost. The factor *M* distinguished peripheral-change trials from congruent trials, with congruent trials as the reference level.

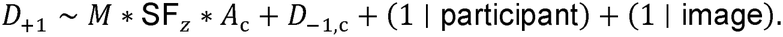

Both models adjusted for *f*−1 duration and allowed the effect of local image properties to vary with critical-saccade amplitude.

#### 2.6.4 Timing of the next saccade

To examine whether a transient reduction in saccade initiation could contribute to the observed preview effects, we conducted an exploratory analysis of the timing of the first saccade following the critical eye movement. Saccade onset was measured relative to both the recorded display update and the offset of the critical saccade.

For this analysis, we retained fixations that began during scene viewing but continued beyond scene offset, treating them as right-censored at the onset of the blank interval. Trials in which the subsequent eye movement could not be reliably identified were also censored. The resulting samples comprised 1,928 trials in Experiment 1 and 1,453 trials in Experiment 2.

Survival functions and the time-dependent rate of saccade initiation (hazard) were estimated. For each time interval *j*, the hazard was defined as

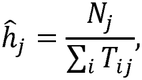

where *N*_*j*_ is the number of saccade onsets within the interval, and *T*_*ij*_ is the time in seconds contributed by trial *i* while at risk. Trials entered the risk set at the offset of the critical saccade and remained at risk until the next saccade or censoring.

We estimated the hazard in 10-ms bins and compared conditions across five temporal windows (0–60, 60–120, 120–180, 180–300, and 300–500 ms). For each postsaccadic image type, the hazard difference was calculated by subtracting the hazard on congruent trials from that on change trials. Negative values indicate a lower rate of saccade initiation following a change. Pointwise and simultaneous 95% confidence intervals were obtained from 5,000 bootstrap samples. Participants were resampled with replacement within each experiment while preserving the pairing of conditions within participants.

### 2.7 Trial flow

Experiment 1 comprised 4,200 trials from 28 participants and Experiment 2 comprised 3,220 trials from 23 participants. Before participant screening, 2,212 and 1,463 trials met all trial-level criteria in Experiment 1 and Experiment 2, respectively. Table 2 shows the selection steps for the 20 participants in Experiment 1 and 21 in Experiment 2 who met the five-trial threshold.

**Table 2.** Trial selection and final analysis samples. Except for the first row, counts refer to participants who met the five-trial threshold in every condition after all trial-level exclusions. Each trial count shows how many trials remained at that step.

| **Selection stage** | **Experiment 1** | **Experiment 2** |
|---|---|---|
| All recorded trials | 4,200 (28 participants) | 3,220 (23 participants) |
| Trials from retained participants | 3,000 (20 participants) | 2,940 (21 participants) |
| Usable eye data | 2,997 | 2,907 |
| Critical saccade identified | 2,358 | 1,932 |
| Critical saccade amplitude ≥2° | 2,194 | 1,741 |
| Valid presaccadic fixation (*f*−1) | 2,103 | 1,603 |
| Valid first postsaccadic fixation (*f*+1) | 1,939 | 1,458 |
| Both fixations within the scene interval | 1,922 | 1,439 |
| Peak velocity ≤800°/s (primary trials) | 1,918 | 1,436 |
| Fixations in the temporal model | 7,063 | 5,257 |

The primary analyses included 1,918 trials in Experiment 1 and 1,436 trials in Experiment 2. The corresponding temporal models included 7,063 and 5,257 fixations. The most frequent trial-level exclusion in both samples was the absence of a reviewed saccade containing the display update marker.

## 3. Results

### 3.1 Experiment 1

#### 3.1.1 The cost of an incongruent preview was greater when fine spatial detail was lost

The primary analysis examined whether a congruent peripheral preview shortened the first postsaccadic fixation (f+1) relative to an incongruent preview (i.e. the preview benefit). Within each comparison, we held the presaccadic foveal image and the postsaccadic scene constant (Figure 2A). The analysis included 1,918 trials from 20 participants. Postsaccadic image type interacted with change locus, F (2, 1903.0) = 6.76, p =.001. This interaction varied with saccade amplitude, F (2, 1898.3) = 3.68, p =.026, suggesting that the effects of the visual change depended partly on the eccentricity at which observers previewed the upcoming fixation region. We evaluated the primary contrasts at the mean saccade amplitude (7.91°) and mean presaccadic fixation duration (328.89 ms). Averaged across postsaccadic image types, f+1 was 50.25 ms shorter after a congruent peripheral preview than after an incongruent one (95% CI [33.09, 67.42], p_Holm_ <.001), consistent with the expected preview benefit (e.g., Dimigen et al., 2012).

**Figure 2.**
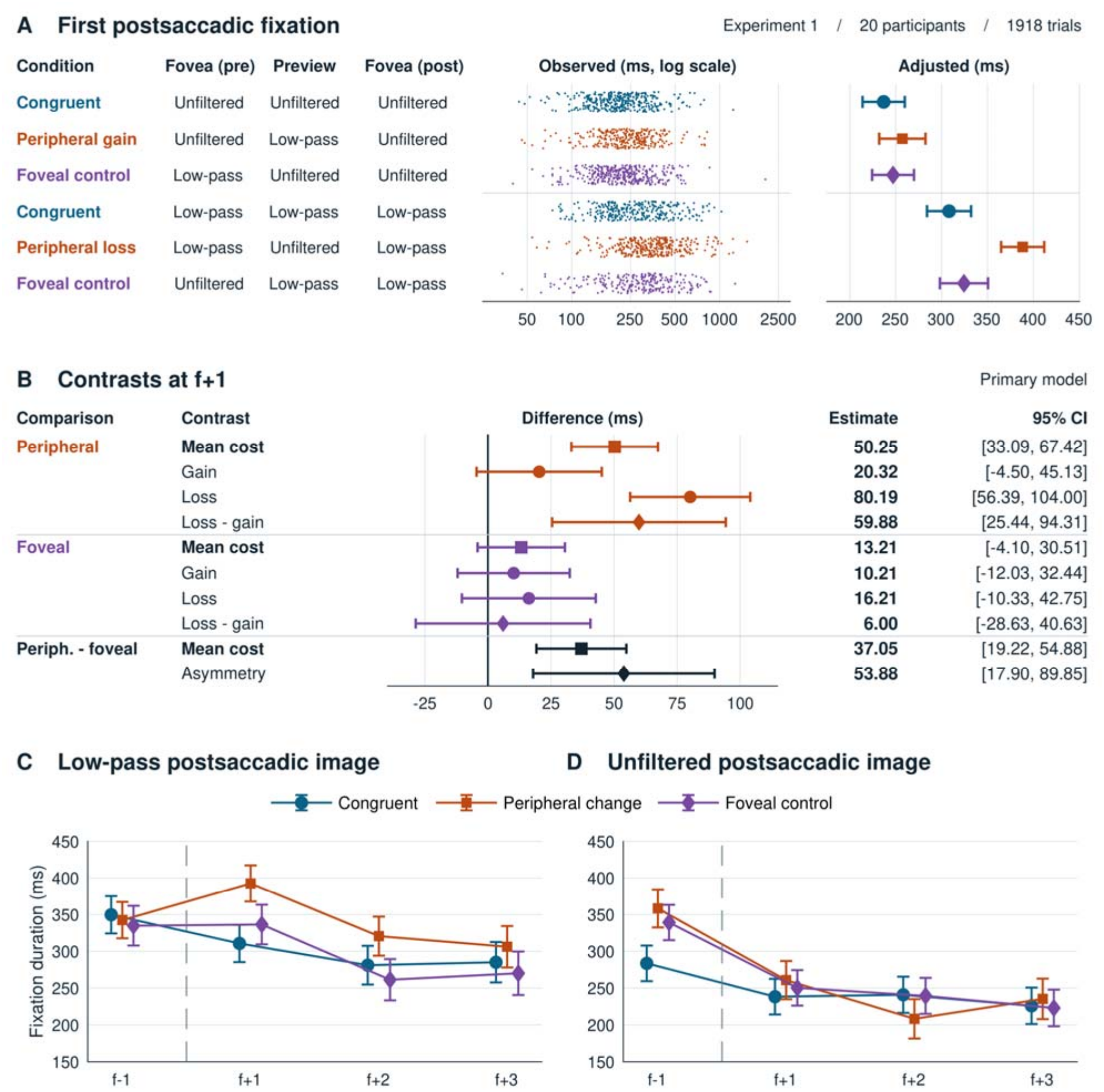
Peripheral preview and fixation duration in Experiment 1. **(A)** Each dot represents one trial. Observed durations use a logarithmic scale and adjusted estimates a linear scale. **(B)** Circles show differences in fixation duration (change minus congruent) for the same postsaccadic image. For the peripheral comparisons, positive differences indicate shorter fixations after congruent previews. Gain and loss label the change trials only (low-pass to unfiltered and unfiltered to low-pass, respectively). Squares show mean costs across directions and diamonds show loss minus gain. The last two rows compare mean costs and asymmetries across loci (peripheral minus foveal). Adjusted estimates in A and contrasts in B come from the primary model at mean saccade amplitude and mean presaccadic fixation duration. **(C–D)** Temporal model estimates at mean saccade amplitude for low-pass (C) and unfiltered (D) images at landing. Dashed lines mark the critical saccade. Bars show pointwise 95% confidence intervals.

Figure 2B shows the estimated costs of peripheral loss and gain relative to their respective congruent conditions. When observers previewed an unfiltered image and landed on a low-pass image (peripheral loss), f+1 was 80.19 ms longer than after a congruent low-pass preview (95% CI [56.39, 104.00], p <.001). Conversely, when observers previewed a low-pass image and landed on an unfiltered image (peripheral gain), f+1 was 20.32 ms longer than after a congruent unfiltered preview, although this difference was not statistically reliable (95% CI [−4.50, 45.13], p =.109). The cost of losing fine spatial detail exceeded that of gaining it by 59.88 ms (95% CI [25.44, 94.31], p <.001).

When the peripheral preview remained congruent and only the previously fixated region changed, the estimated mean cost was 13.21 ms (95% CI [−4.10, 30.51], p_Holm_ =.543). The mean cost was 37.05 ms greater for peripheral than for foveal changes (95% CI [19.22, 54.88], p_Holm_ <.001). The difference between loss and gain was also greater for peripheral than for foveal changes (Ω = 53.88 ms, 95% CI [17.90, 89.85], p =.003).

The results remained consistent when we required at least eight valid trials per experimental cell (15 participants, 1,577 trials). The mean preview benefit was 55.17 ms, and the cost of peripheral loss exceeded that of peripheral gain by 65.69 ms (95% CI [27.19, 104.19], p <.001).

#### 3.1.2 Time course of the peripheral preview effect

We examined how differences between preview conditions evolved from the last presaccadic fixation (f−1) through the first three postsaccadic fixations (f+1 to f+3, Figure 2C–D). The temporal model included 7,063 fixations and revealed an interaction among fixation index, postsaccadic image type, and change locus, F(6, 5082.6) = 7.71, p <.001. For low-pass images at landing (Figure 2C), the difference between peripheral loss and congruent trials was small at f−1 (−7.24 ms, 95% CI [−32.90, 18.42], p_Holm_ =.595). From f−1 to f+1, fixations lengthened by 50.10 ms on loss trials (p_Holm_ <.001) and shortened by 38.99 ms on congruent trials (p_Holm_ =.006). The gap widened by 89.09 ms (95% CI [53.82, 124.36], p <.001). On foveal loss trials, the estimated change was 1.60 ms (95% CI [−26.97, 30.16], p_Holm_ =.913).

For unfiltered images at landing (Figure 2D), the largest difference preceded the saccade. With an unfiltered image at the current fixation, f−1 lasted 74.73 ms longer with a low-pass peripheral preview than with a congruent unfiltered preview (95% CI [48.94, 100.53], p_Holm_ <.001). Fixations then shortened by 97.51 ms on gain trials and by 45.24 ms on congruent trials. The gap narrowed (change = −52.27 ms, 95% CI [−87.70, −16.85], p =.004). From f−1 to f+1, the difference between the loss and gain contrasts increased by 141.37 ms for peripheral changes (95% CI [91.27, 191.46], p <.001) and by 84.18 ms for foveal changes (95% CI [33.88, 134.47], p =.001). Averaged across image types, the estimated change in the peripheral preview contrast was 18.41 ms (95% CI [−6.53, 43.35]).

To further characterize these changes, we calculated the percentage change in fixation duration from f−1 to f+1 within each condition. When observers lost fine spatial detail at the saccade target, fixation duration increased by 14.64% (95% CI [7.26, 22.66]). Conversely, when they gained fine detail, fixation duration decreased by 27.22% (95% CI [−33.71, −20.45]). In the foveal control conditions, gaining detail produced a comparable reduction in fixation duration (−26.20%), whereas losing detail left fixation duration virtually unchanged (+0.48%). Thus, while shortening fixation duration after a gain in detail was similar across change loci, the prolongation associated with losing detail appeared more pronounced when the loss occurred at the saccade target.

Finally, at f+2, fixations were 39.45 ms longer on peripheral loss trials (95% CI [11.19, 67.71]) and 32.57 ms shorter on peripheral gain trials (95% CI [−59.63, −5.52]) than on the corresponding congruent trials. The estimated loss effect at f+3 was sensitive to the scene boundary. With the velocity criterion held constant, restricting fixations to the scene viewing interval reduced the estimate from 46.53 to 21.04 ms (95% CI [−9.76, 51.84]).

#### 3.1.3 Presaccadic fixation duration depended on both foveal and peripheral detail

We examined whether the effect of peripheral filtering on f−1 depended on foveal detail. This analysis and the local image analyses used the original 1,939 trials, before the additional timing and velocity exclusions. With an unfiltered foveal image, low-pass filtering the periphery lengthened f−1 by 72.61 ms (from 287.75 to 360.36 ms, 95% CI [43.03, 102.18], p <.001). With a low-pass foveal image, the increase was 9.72 ms (from 351.78 to 361.50 ms, 95% CI [−19.75, 39.18], p =.518). Foveal and peripheral filtering interacted (β = −62.89 ms, 95% CI [−104.41, −21.37], p =.003). Thus, the effect of peripheral filtering on fixation duration was greatest when fine detail remained available in the fovea, the visual configuration preceding peripheral gain. This finding helps explain why the largest difference between preview conditions was already present before the eyes moved in the gain condition.

#### 3.1.4 Local spatial-frequency changes and fixation duration

Across 1,899 trials with local spectral measurements, the mean spatial-frequency centroid at the landing region rose from 0.99 to 3.40 cycles/degree for peripheral gain and fell from 3.48 to 0.99 cycles/degree for peripheral loss. It remained unchanged on congruent and foveal control trials. The local root-mean-square difference between preview and postsaccadic patches did not reliably predict f+1 duration in either direction. Similarly, there was no reliable evidence that the spatial-frequency centroid of the source patch modulated the preview benefit.

### 3.2 Experiment 2

#### 3.2.1 The cost of an incongruent preview remained greater when fine spatial detail was lost

Experiment 2 examined whether the preview benefit persisted when the peripheral preview and the postsaccadic image contained largely complementary ranges of spatial frequencies. We further asked whether losing fine spatial detail would still carry a greater cost than gaining it under these conditions. As in Experiment 1, we varied the peripheral preview while holding the presaccadic foveal image and the postsaccadic scene constant within each comparison (Figure 3A). The analysis included 1,436 trials from 21 participants. The three-way interaction between postsaccadic image type, preview congruency, and saccade amplitude was not significant, F(1, 1421.9) = 0.15, p =.696. As in Experiment 1, we evaluated the primary contrasts at the mean saccade amplitude and mean presaccadic fixation duration. Averaged across postsaccadic image types, f+1 was 55.45 ms shorter after a congruent peripheral preview than after an incongruent one (95% CI [37.79, 73.11], p_Holm_ <.001), confirming the preview benefit observed in Experiment 1.

**Figure 3.**
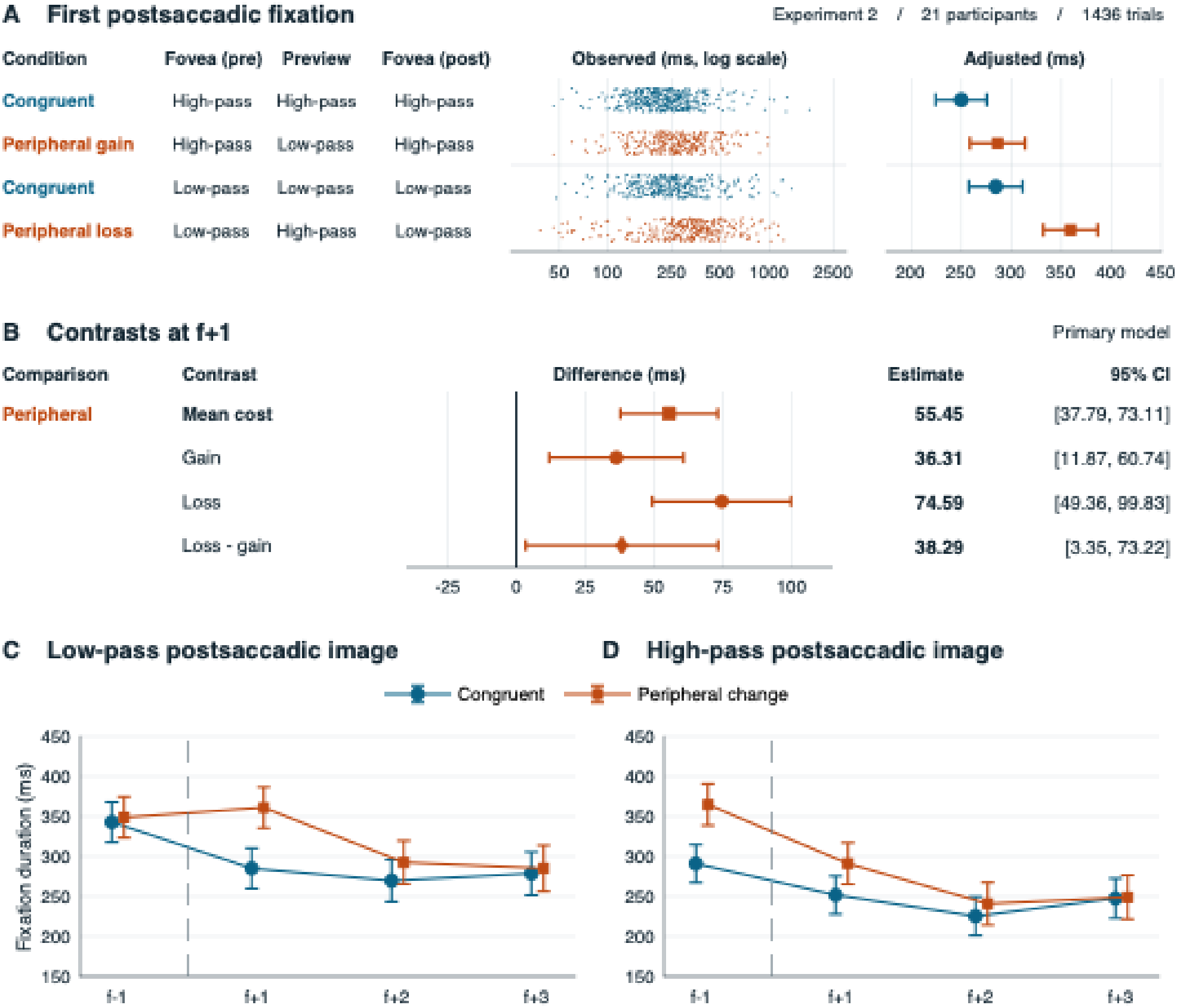
Peripheral preview and fixation duration in Experiment 2. (A) Each dot represents one trial. Observed durations use a logarithmic scale and adjusted estimates a linear scale. (B) Circles show differences in fixation duration (incongruent minus congruent) for the same postsaccadic image. For each image type, positive values indicate shorter fixations after congruent previews. Gain and loss label the incongruent trials only (low-pass to high-pass and high-pass to low-pass, respectively). The square shows the mean preview benefit and the diamond shows loss minus gain. Adjusted estimates in A and contrasts in B come from the primary model at mean saccade amplitude and mean presaccadic fixation duration. (C–D) Temporal model estimates at mean saccade amplitude for low-pass (C) and high-pass (D) images at landing. Dashed lines mark the critical saccade. Bars show pointwise 95% confidence intervals.

We next examined whether the cost of an incongruent preview depended on the direction of the spatial-frequency change (Figure 3B). When observers previewed a high-pass image and landed on a low-pass image (peripheral loss), f+1 was 74.59 ms longer than after a congruent low-pass preview (95% CI [49.36, 99.83], p <.001). Conversely, when observers previewed a low-pass image and landed on a high-pass image (peripheral gain), f+1 was 36.31 ms longer than after a congruent high-pass preview (95% CI [11.87, 60.74], p =.004). As in Experiment 1, the cost of losing fine spatial detail exceeded that of gaining it, with a difference of 38.29 ms (95% CI [3.35, 73.22], p =.032).

The estimated difference between loss and gain remained remarkably stable across sensitivity analyses, although both confidence intervals included zero. Before the additional timing and velocity exclusions, the difference was 38.52 ms (95% CI [−0.76, 77.81], p =.055). When we required at least eight valid trials per experimental cell (15 participants, 1,159 trials), the mean preview benefit was 54.81 ms, and the cost of peripheral loss exceeded that of peripheral gain by 38.00 ms (95% CI [−2.17, 78.16], p =.064).

Thus, even when the two versions of the scene contained largely complementary spatial-frequency information, incongruent previews prolonged the first postsaccadic fixation in both directions. The cost was again greater when fine spatial detail was lost.

#### 3.2.2 The time course of the preview effect depended on transition direction

As in Experiment 1, we examined how differences between preview conditions evolved from the last presaccadic fixation (f−1) through the first three postsaccadic fixations (f+1 to f+3). The temporal model included 5,257 fixations and revealed an interaction between fixation index, postsaccadic image type, and preview congruency, F(3, 5235.8) = 5.63, p <.001. When observers previewed a high-pass image and subsequently landed on a low-pass image (peripheral loss, Figure 3C), the difference from congruent viewing was small at f−1 (5.88 ms, 95% CI [−20.57, 32.33], p_Holm_ =.663). From f−1 to f+1, fixation duration decreased by 57.85 ms on congruent trials (pHolm <.001) but remained relatively stable on loss trials (+12.16 ms, 95% CI [−14.55, 38.87], p_Holm_ =.372). Consequently, the difference between preview conditions increased by 70.01 ms across the saccade (95% CI [32.68, 107.35], p_Holm_ <.001).

When observers previewed a low-pass image and subsequently landed on a high-pass image (peripheral gain, Figure 3D), the largest difference again preceded the saccade. With a high-pass image at the current fixation, f−1 lasted 73.75 ms longer with a low-pass peripheral preview than with a congruent high-pass preview (95% CI [48.38, 99.11], p_Holm_ <.001). From f−1 to f+1, fixation duration decreased by 73.60 ms on gain trials and by 39.26 ms on congruent trials. The difference between preview conditions therefore narrowed, although this reduction was not statistically reliable (−34.34 ms, 95% CI [−70.09, 1.42], pHolm =.060).

The change in the cost of peripheral loss exceeded that of peripheral gain by 104.35 ms (95% CI [52.60, 156.10], p <.001). Averaged across postsaccadic image types, the change in the preview contrast was 17.84 ms (95% CI [−7.98, 43.66]).

From f−1 to f+1, the estimated change in fixation duration was +3.49% on peripheral loss trials (95% CI [−4.02, 11.62]) and −20.18% on peripheral gain trials (95% CI [−26.87, −13.12]). At f+2 and f+3, the estimated differences between congruent and incongruent previews ranged from 1.45 to 23.00 ms, and all four confidence intervals included zero. Taken together, both experiments revealed a consistent temporal pattern. When fine detail was lost, differences between preview conditions emerged primarily after the eyes landed. When fine detail was gained, these differences were already largest before the saccade. In both experiments, gaining detail was accompanied by a substantial shortening of fixation duration across the saccade, whereas losing detail either prolonged fixation duration or left it relatively unchanged.

### 3.3 Timing of the next saccade

We explored whether the timing of the next saccade showed an early dip consistent with saccadic inhibition. Only 49 saccades in Experiment 1 and 38 in Experiment 2 began 60– 120 ms after the display update marker, limiting our ability to detect a brief reduction in saccade initiation. Between 180 and 300 ms after the marker, the rate of saccade initiation was lower on peripheral loss trials than on congruent trials in both experiments. The differences were −2.57 events/s in Experiment 1 (simultaneous 95% CI [−3.91, −1.24]) and −4.12 events/s in Experiment 2 (simultaneous 95% CI [−5.90, −2.35]). For peripheral gain, the corresponding differences were −1.89 events/s in Experiment 1 (simultaneous 95% CI [−4.41, 0.63]) and −3.45 events/s in Experiment 2 (simultaneous 95% CI [−5.48, −1.41]). At 300–500 ms, all four intervals included zero.

## 4 Discussion

Before we look directly at an object, we usually catch a glimpse of it in our peripheral vision. That glimpse helps us decide where to look (Ludwig et al., 2014). We asked how the spatial-frequency content of this preview shapes subsequent foveal processing of the same region. In both experiments, the first postsaccadic fixation was shorter on average after a congruent peripheral preview than after an incongruent one, consistent with previous reports of a preview benefit (Buonocore et al., 2020; Dimigen et al., 2012; Rayner, 1975; Huber-Huber et al., 2019). The cost of an incongruent preview depended on whether observers lost or gained fine detail. In Experiment 1, when observers previewed an unfiltered scene and landed on a low-pass image, their first fixation was longer than after a congruent low-pass preview. For the reverse transition, the estimated cost was smaller and not statistically significant. Both the average cost of a change and the difference between loss and gain were greater for peripheral changes than for changes confined to the previously fixated region. In Experiment 2, the low-pass and high-pass images contained largely complementary spatial frequencies. Both transitions therefore removed information available in the preview. Yet the delay relative to congruent viewing was greater when observers lost fine detail than when they lost coarse structure.

### Correspondence between the preview and the foveal image

A preview need not be identical to the foveal image to facilitate processing. Readers can benefit from seeing only part of an upcoming word (Schotter et al., 2012). In scenes, a visually similar preview can facilitate object recognition (Castelhano & Pereira, 2018). An intact face preview attenuates the postsaccadic N170 relative to a scrambled preview even when the two faces depict different people (Buonocore et al., 2020). Our findings suggest that, when correspondence is partial, it also matters whether the information available in the preview is preserved or lost upon foveation.

Previous studies have shown that blurring a scene during a saccade prolongs the ensuing fixation (Henderson et al., 2014). Glaholt et al. (2013) further found that removing high spatial frequencies prolonged fixations more than removing low spatial frequencies. Inverting or mirror-reversing the scene abolished this difference, suggesting that the effect depended partly on the representation established before the eyes moved. In our experiments, we isolated the contribution of the peripheral preview by holding the presaccadic foveal image and the postsaccadic scene constant within each comparison. Experiment 1 is particularly informative in this respect. When observers previewed a low-pass image and subsequently inspected the unfiltered scene, the coarse structure available in the preview was preserved and supplemented by finer detail. In the reverse direction, the same coarse structure was preserved, but the finer detail available in the preview disappeared. Despite the overlap in spatial-frequency content being the same in both directions, losing fine detail carried a substantially greater cost than gaining it.

### A coarse-to-fine account of transsaccadic visual processing

Cone density declines steeply with increasing eccentricity (Curcio et al., 1990), and looking directly at an object usually reveals detail that was difficult to resolve in the periphery (Stewart et al., 2020). In classic accounts of scene recognition, low spatial frequencies provide an initial, coarse representation that guides the analysis of finer detail (Schyns & Oliva, 1994; Bar et al., 2006). Consistent with this account, Trouilloud et al. (2020) found that observers categorized scenes more accurately when they saw the periphery before the center than in the reverse order.

Coarse-to-fine processing is also evident in the oculomotor system. In the macaque superior colliculus (SC), neurons respond earlier to low than to high spatial frequencies, even when they prefer high spatial frequencies (Chen et al., 2018). Yu et al. (2026) report that this temporal ordering is stronger in the SC than in the primary visual cortex (V1) and persists in reafferent responses after gaze shifts. Our findings suggest that a similar principle may operate across successive fixations. When observers preview a coarse image, the apparent lack of detail may simply reflect the limited resolution of peripheral vision. Looking directly at the same region usually reveals finer detail. When observers can already resolve detail in the periphery, however, they can reasonably expect it to remain visible at fixation. Its disappearance may violate this expectation, requiring observers to revise their initial representation and delaying the next eye movement.

Experience can also shape how observers integrate visual information across spatial scales. In a rapid face-matching task, Cuomo et al. (2026) found that presenting high spatial frequencies before low spatial frequencies improved matching accuracy relative to the reverse sequence, but only for familiar upright faces. More directly, experience with the sensory consequences of eye movements can shape expectations about future foveal input. After an object repeatedly changed spatial frequency during saccades, observers judged its peripheral spatial frequency as closer to the one seen at fixation (Herwig & Schneider, 2014). Repeated changes in face orientation during saccades also reduced the subsequent benefit of a congruent preview (Huber-Huber & Melcher, 2021). If the unexpected loss of fine detail interferes with foveal processing, learning to anticipate that loss should reduce the postsaccadic delay for the same image pairs. In both experiments, losing detail meant landing on a low-pass image. If filtering reduced the precision of foveal estimates, observers may have relied more on the preview, as in orientation judgments (Ganmor et al., 2015; Wolf & Schütz, 2015). One way to test this alternative is to present previews sharper or blurrier than the same postsaccadic image. In Experiment 2, the presaccadic foveal image also reliably predicted the spatial-frequency content of the postsaccadic scene. The extent to which observers learned this regularity, and how such learning interacted with expectations acquired through everyday visual experience, remains to be determined.

### The time course of the preview effect

During free viewing, a peripheral preview can influence both when observers leave their current fixation (Einhäuser et al., 2020) and how long they inspect the next target (Wolf et al., 2022). In both experiments, when fine detail was lost, differences between preview conditions emerged primarily after the eyes landed, consistent with the possibility that the disappearance of expected detail interfered with foveal processing. When fine detail was gained, however, the largest difference preceded the saccade. The longer presaccadic fixations may reflect the difficulty of selecting the next saccade target when peripheral detail is attenuated (Laubrock et al., 2013; Cajar et al., 2016). Without a neutral baseline, we cannot distinguish facilitation by congruent previews from interference by incongruent ones (Huber-Huber et al., 2021). Fixation duration also provides only an indirect measure of visual processing (Henderson & Smith, 2009). Sulewski et al. (2026) found that fixation duration varied with the predicted memorability of scene regions but was poorly explained by ventral-stream processing times. The preview may therefore influence perception, memory encoding, or both.

### The role of saccadic inhibition

The display update itself could have delayed the next saccade. Abrupt visual changes can briefly interrupt saccade preparation, producing a characteristic early dip in saccade rate (Bompas & Sumner, 2011; Buonocore & McIntosh, 2008; Reingold & Stampe, 2002, 2004). This saccadic inhibition varies with stimulus size and location in humans (Buonocore & McIntosh, 2012) and with spatial frequency in macaques (Khademi et al., 2023). Spatial frequency also affects microsaccade timing during free viewing (Kadosh & Bonneh, 2022). Importantly, for a given scene and fixation location, reversing the direction of the spatial-frequency transition preserves the magnitude of the pixel-wise image change. A mechanism driven solely by the magnitude of the visual transient would therefore predict comparable inhibition following gains and losses of fine detail. The greater cost associated with losing detail is difficult to reconcile with such an account. However, because saccadic inhibition itself is sensitive to spatial frequency (Khademi et al., 2023), the response’s temporal dynamics provide a more direct test of its contribution. An account based on saccadic inhibition predicts different early dips for different previews of the same postsaccadic image. In both experiments, the clearest reduction in saccade rate following the loss of detail came later. A brief interruption is therefore unlikely to explain the full delay, although too few early saccades occurred to rule out a contribution.

In our view, saccadic inhibition serves a *stop before you go* function. When a new event competes for gaze, a brief pause can allow voluntary control to guide the next eye movement (Buonocore et al., 2017; Buonocore & Hafed, 2023). During ordinary exploration, new retinal input is an expected consequence of looking at a chosen location. Even the motion streaks generated during the saccade can help link successive views of a target (Schweitzer & Rolfs, 2021). What may be unexpected at landing is the content of the new input.

### Linking peripheral and foveal information across saccades

The timing of foveal input also matters. When observers judged a face’s tilt, a brief blank at landing abolished the advantage of a congruent preview (Melcher & Deodato, 2026). Kämmer et al. (2026) showed that activity in human foveal V1 carried information about the shape of peripheral targets even when they disappeared before foveation. Using magnetoencephalography, Fabius et al. (2020) found that the spatial frequency of the preview remained decodable as the response to the new input emerged. This temporal overlap provides an opportunity to compare the two views. In macaques, foveal SC neurons showed stronger responses, on average, to the same postsaccadic grating when its spatial frequency differed from that of the preview (Zhang et al., 2025). This pattern occurred for both increases and decreases in spatial frequency. Whether losing fine detail evokes a stronger prediction error than gaining it remains open. Even if the neural signal were equally strong in both directions, observers might need more time to reconcile the two views when expected detail is missing. Recording collicular activity and fixation duration together while varying how often fine detail disappears could help distinguish these possibilities.

Taken together, our findings are consistent with a coarse-to-fine account of transsaccadic processing. Gaining detail upon foveation may allow us to build on an initial impression. Losing detail we expected to see may require us to revise it, delaying the next eye movement.

## Data and Code Availability

The authors will make the anonymized preprocessed data, experimental stimuli, and MATLAB scripts needed to reproduce the analyses and figures publicly available in an online repository. Raw eye-tracking data will be available from the corresponding author upon reasonable request.

## Author Contributions

Maddalena Vasto. Conceptualization, methodology, validation, formal analysis, investigation, writing – original draft, writing – review and editing, and visualization.

Fatima Calace. Conceptualization, methodology, validation, formal analysis, investigation, writing – original draft, writing – review and editing, and visualization.

Giovanni Mario Capolongo. Conceptualization, methodology, software, validation, formal analysis, investigation, writing – original draft, writing – review and editing, and visualization.

Alessio Fracasso. Resources, writing – original draft, writing – review and editing, visualization, and supervision.

Antimo Buonocore. Conceptualization, methodology, software, validation, formal analysis, resources, data curation, writing – original draft, writing – review and editing, visualization, and supervision.

## Declaration of AI and AI-assisted Technologies

Research tasks. We used DALL·E through ChatGPT (OpenAI) to generate the naturalistic scenes. We used Codex (OpenAI) to help develop, revise, and check MATLAB scripts for data analysis and figure preparation.

Manuscript preparation. We used ChatGPT (OpenAI) to help draft and revise portions of the manuscript and to improve clarity and readability. The authors reviewed and edited the text and take full responsibility for its content.

## Funding Information

This research received no specific grant from any funding agency in the public, commercial, or not-for-profit sectors.

## Competing Interests

The authors declare no competing interests.

## Notes

### Competing Interest Statement

The authors have declared no competing interest.

